# Familiar landscapes remap the celestial compass in desert ants

**DOI:** 10.64898/2026.12.14.773486

**Authors:** Amany A Amin, Patrick Schultheiss, Antoine Wystrach, Cody A Freas

## Abstract

Celestial cues provide animals with compass information^1–5^, yet their positions in the sky move continuously, so animals must either anchor them using stable references^6–8^ or predict their movement when they are obscured^8–11^. Desert ants (*Cataglyphis*) time compensate for their celestial compass using an internal clock, but predictions of the sun’s movement show systematic errors, the largest of which occur around noon^12,13^. Here we show that familiar landscapes can recalibrate a drifted celestial compass. A brief view (glimpse) of the sky paired with the familiar nest scene removed these errors, whereas the same pairing at an unfamiliar site did not. When the sky was mirrored during a nest glimpse, the ants accepted the reversed sky as correct, despite it being one they could never encounter in nature. When tested later under the natural sky, they ran their home vector backwards, away from the nest. The familiar scene therefore remaps the compass to whatever sky it is paired with. This remapping occurred only after a time in darkness, as ants with a recent view of the sky ignored the mirrored sky. A model, in which reliable cues remap the compass inputs of less reliable ones in the insect head-direction system based on temporal reliability^14,15^, predicts these results. The same rule can account for how views are learned against a reliable celestial compass and how celestial movement is anchored to the landscape^8,16^. This suggests a general principle for animal navigators where the most reliable cue anchors the compass, regardless of cue type, allowing ants to correct their celestial compass before venturing into unfamiliar terrain.

## Results and Discussion

### Nest panorama corrects a distorted celestial compass

Ants and bees rely heavily on a celestial compass for path integration (PI)^2,5^. When deprived of the sky for hours, they predict the movement of celestial cues across the day^8,10,11^, but these predictions are least accurate around solar noon, when the sun’s azimuth changes fastest, so errors accumulate in their PI heading^13^. However, the insect head-direction system is not tied to only celestial cues, as it can also be anchored to the terrestrial scene^14,15,17,18^. In honeybees, landmarks around the nest are linked to the sun’s course, allowing bees to infer the sun’s position from the landscape under overcast skies^6,7^. Whether a familiar scene can instead correct a drifted celestial compass, by remapping the visible sky is unknown.

Foragers were captured at a feeder 10m from their nest. Individuals were kept in darkness from capture until after 13:00 h, which produces predictable counterclockwise errors in the expression of their PI home vectors relative to true nest direction^13^ (Figure 1A). Each forager was then released for 60 s either at their nest (Nest Glimpse), or at an unfamiliar site (Unfamiliar Glimpse), and subsequently tested at a distant unfamiliar site, where the ants expressed their PI home vector.

**Figure 1.**
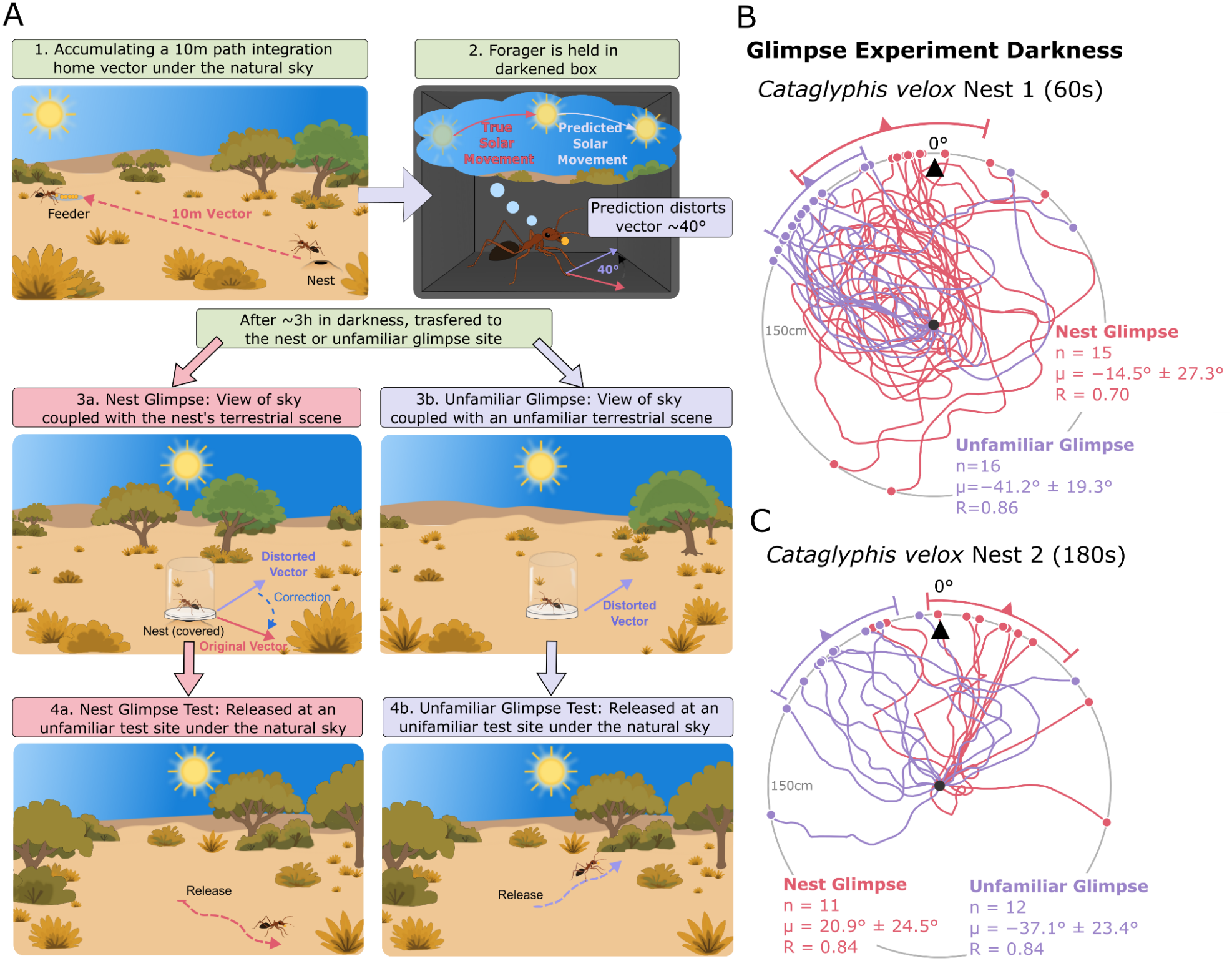
A glimpse of the sky with a familiar scene corrects the solar prediction. (A) Experimental procedure. Foragers carrying a 10 m home vector were collected at a feeder and held in darkness for 1.5–5 h, which rotates their PI vector counterclockwise of the nest compass direction (STAR Methods). Foragers then glimpsed the current sky either at the nest entrance with its familiar scene (Nest Glimpse) or at an unfamiliar site (Unfamiliar Glimpse) for 60 s (Nest 1) or 180 s (Nest 2), and were tested at a distant unfamiliar site under the natural sky. (B) Nest 1, 60 s glimpse. Nest Glimpse (n=15): μ ± 95% CI=−14.5°±27.3°, R=0.70. Unfamiliar Glimpse (n=16): −41.2°±19.3°, R=0.86, Watson’s test, Y=5.68, p=0.017. (C) Nest 2, 180 s glimpse in a glass jar. Nest Glimpse (n=11): 20.9°±24.5°, R=0.84. Unfamiliar Glimpse (n=12): −37.1°±23.4°, R=0.84. Watson–Williams test, F(1,21)=15.68, p<0.001. Pink, Nest Glimpse; Purple, Unfamiliar Glimpse. Lines, individual paths; circles, headings at 150 cm crossing; black triangle, true nest compass direction (0°); coloured arrowheads, mean direction (μ); arcs, 95% CI.

At Nest 1, Unfamiliar Glimpse foragers (n=16) showed the predicted counter-clockwise error (μ±95%CI at 150 cm: −41.2°±19.3°, Figure 1B), consistent with overestimating solar movement^13^. In contrast, Nest Glimpse foragers headed towards the correct PI/Feeder-to-Nest compass direction (−14.5°±27.3°; 0° within CI). The two conditions significantly differed in their headings at 150cm (Watson’s test, Y=5.68, p=0.017; Figure 1B), as did their headings at 50 cm and their full-path mean vectors (Tables S1, S2). A familiar scene is therefore needed for solar corrections, as the current sky viewed with an unfamiliar landscape produced no recalibration. A pilot in *Cataglyphis nodus* with 30 s glimpses showed a significant but partial correction (Figure S1; STAR Methods). We repeated the experiment at a second nest with a 180 s glimpse from within a glass jar (Figure 1A). Unfamiliar Glimpse foragers again kept the counter-clockwise error (−37.1°±23.4°), while Nest Glimpse foragers were aligned with the feeder-to-nest compass direction (20.9°±24.5°, 0° within the CI ; Watson–Williams, F_(1,21)_=15.68, p<0.001; Figure 1C; Table S1, S2). Thus, a view of the sky paired with the familiar scene enables ants to correct for celestial compass errors accumulated in the dark. A minute seems sufficient for the correction to occur.

### The nest panorama recalibrates the compass to a mirrored sky

If the familiar scene remaps how celestial cues are anchored to the ant head-direction system, rather than simply recalling a solar memory^6^, an artificially mirrored sky seen simultaneously with the nest’s terrestrial surroundings should reverse the celestial cue mapping. This would cause individuals to subsequently follow their PI home vector in the opposite direction under a natural sky. We repeated the glimpse procedure at Nest 1 (180 s) with two mirrors. One hid the sun’s position in the south, instead reflecting the northern sky’s empty but strongly anti-sun polarised sky. The other reflected the sun, positioned in the south, into the northern sky, 180° from its true position, which does not naturally occur in the northern hemisphere. Mirrors only mirrored sky and not the terrestrial scene (Figure 2A, Figure S3).

**Figure 2.**
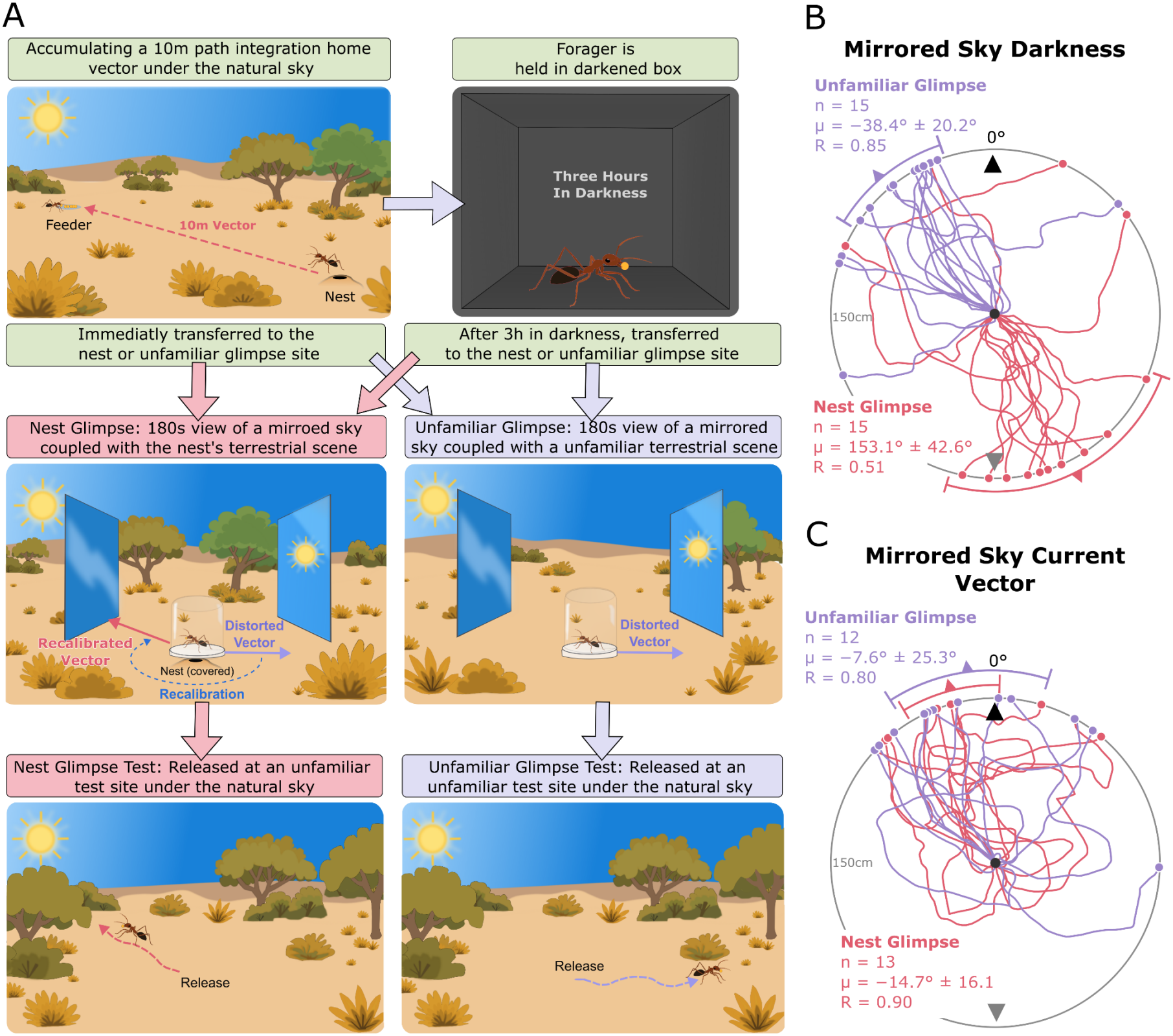
Familiar views remap an uncertain compass to whatever sky is visible, even an impossible one. (A) Foragers glimpsed the sky for 180 s from a glass jar at the nest entrance or an unfamiliar site while two mirrors reflected the sun and sky 180° from their true positions, then were tested at a distant unfamiliar site under the natural sky. Dark-held foragers were treated as in Figure 1; current-vector foragers were taken directly from the feeder. (B) Nest 1, held in darkness. Nest Glimpse (n=15): μ ± 95% CI=153.1°±42.6°. Unfamiliar Glimpse (n=15): −38.4°±20.2°. Watson’s test, Y=68.31, p<0.001. (C) Nest 1, current vector. Nest Glimpse (n=13): −14.7°±16.1°. Unfamiliar Glimpse (n=12): −7.6°±25.3°. Watson–Williams test, F_(1,23)_=0.28, p=0.60. Pink, Nest Glimpse; Purple, Unfamiliar Glimpse individual paths; circles, heading directions at 150 cm; black arrow, true nest compass direction, grey arrow, mirrored sky nest compass direction; arrows, mean direction (μ), arcs, 95% CI. R, vector length.

Nest Glimpse foragers tested under a natural sky headed away from the true feeder-to-nest compass direction (153.1°±42.6°), with 180° (anti-nest) within the CI, consistent with a compass remapped to the mirrored sky. Mirrored Unfamiliar Glimpse foragers kept their solar prediction error (−38.4°±20.2°), matching unmirrored controls (−41.2°±19.3°). The two groups’ headings significantly differed (Watson’s test, Y=68.31, p <0.001; Figure 2B). Headings at 50 cm and across the full path showed the same pattern (Table S1, S2). The familiar scene therefore remapped the compass to whatever sky it was paired with, including a sky these northern hemisphere ants could never see in nature.

### Ants with a recently anchored sky resist recalibration

If time in darkness lowers the reliability of the celestial estimate, foragers that had just seen the sky should ignore the same mirrored sky. Foragers taken directly from the feeder and given the mirrored glimpse headed toward the correct nest compass direction after both Nest (−14.7° ±16.1°) and Unfamiliar Glimpses (−7.6°±25.3°; Watson–Williams test, F_(1,23)_=0.28, p=0.60; Figure 2C; Table S2). Terrestrial cues therefore remap celestial cues only after some hours in the dark, when the latter have become unreliable.

### A reliability-based head-direction model predicts compass remapping

In *Drosophila*, the head-direction system within the highly conserved central complex (CX)^19,20^ can be anchored via an array of sensory cues, including the visual scene, which is learned and mapped via experience^15,17,18^. Mapping occurs through Hebbian plasticity at the synapses from inhibitory ring neurons, which carry sensory cues onto the compass EPG neurons with instruction coming from neuromodulatory feedback of compass activity onto the sensory inputs^15,18,21^. Recent work using mechanosensory wind direction and visual cues showed that a reliable cue can remap an unreliable one based on the relative difference in their reliability^14^. In *Cataglyphis* ants, experience of the sky during learning walks triggers a volume increase in the CX, which supports the idea of a plastic celestial compass mapping^22^. Ants are known to weigh celestial against terrestrial cues as their reliability changes^23,24^, but how these cues interact in the insect compass remains unresolved^16^. Here, we asked whether the same principle, applied to terrestrial and celestial cues, could capture our behavioural findings.

To test this, we built a simple model of the CX head-direction system with two cues, the celestial compass and the terrestrial scene, each anchored to the compass by a learned mapping (Figure 3A; STAR Methods). The compass encodes the ant’s current heading and each cue contributes to it through a learned mapping that converts where the cue appears into an estimate of that heading. We represent each mapping as a vector, **M**. Its direction is the head-direction estimate derived from the cue, and its length is how well the mapping is learned. These correspond to both the position and depth of a notch of depressed ring neuron to EPG inhibitory weighting (Figure 3B). The model has three principles, the first of which is that, a cue’s reliability depends on both how well it is learned and on how long ago it was last anchored (R = | **M**| / (1 + Δt/τ)), described by a hyperbolic decay consistent with Temporal Weighting^25^. This reliability decays relatively quickly for the moving sky (τ_S_=1 h) and slowly for a terrestrial scene (τ_T_=24 h), calibrated on *Melophorus* desert ants^24^. Second, the heading estimate (EPG bump) is the reliability-weighted vector sum of the cues, which the insect compass circuit can compute^26^, analogous to the Bayesian ring attractor^27^. Third, each mapping is pulled, through ring neuron–EPG plasticity, toward this heading at a rate proportional to its own unreliability and the other cue’s reliability, so an unreliable cue is only remapped when a reliable reference is present (Figure 4B). The remapping rate (η=0.038 s^−1^) was calibrated independently from a *C. nodus* pilot study (STAR Methods).

**Figure 3.**
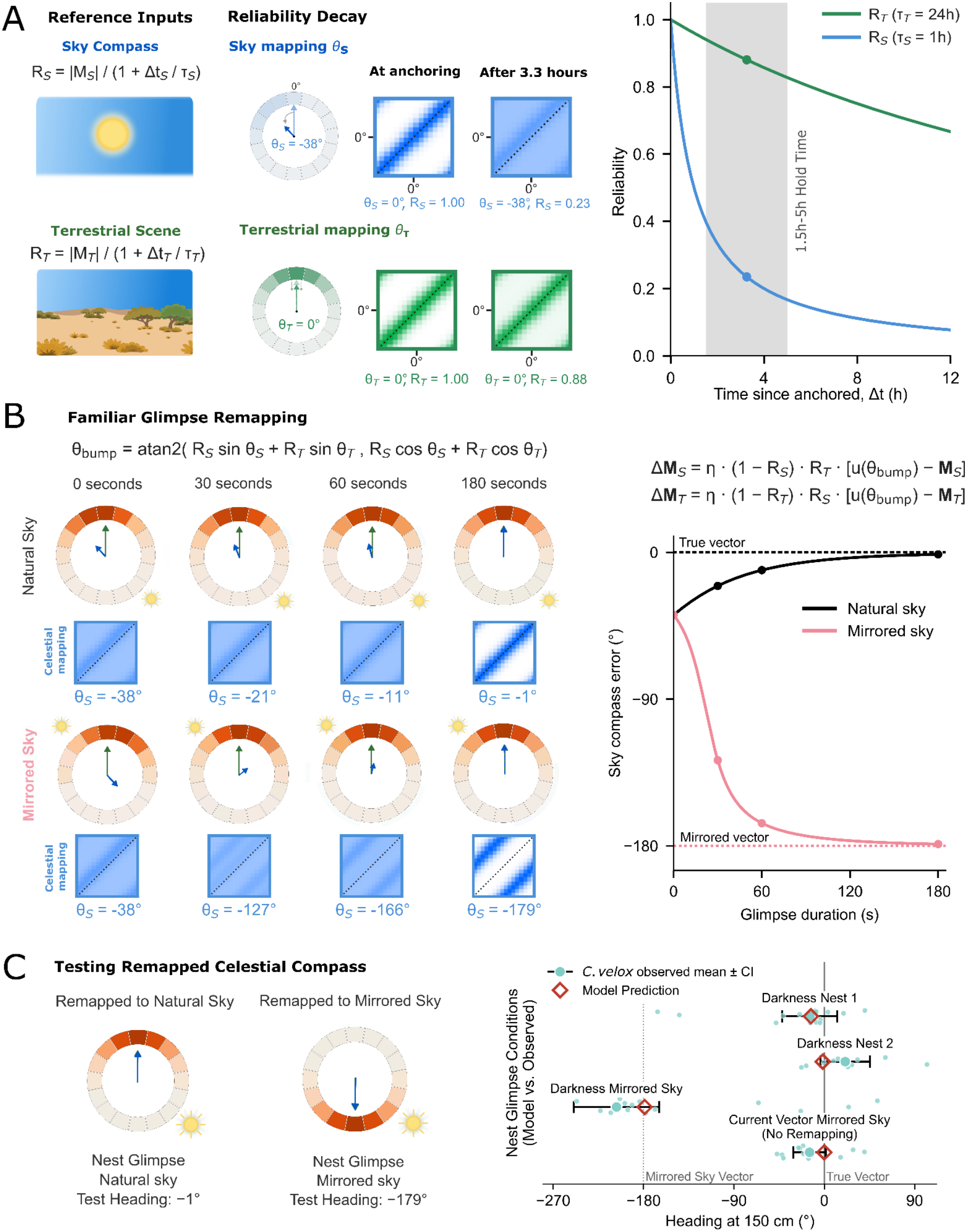
Reliability-gated plasticity in the insect head-direction circuit predicts compass remapping by the familiar scene. (A) Each cue maps onto the compass as a vector (direction, heading indicated; length, reliability). After 3.3 h in darkness the sky mapping has drifted (θ_S_=−38°) and become unreliable (R_S_=0.23), while the nest scene remains reliable (R_T_=0.88; Eq. 1). Ring shading and arrow length show reliability. The matrix shows ring neuron to EPG weights, with a notch of depressed inhibitory weights marking the mapping. Reliability decay, τ_S_=1 h, τ_T_=24 h. The grey band shows the range of hold times and dots show the R at 3.3 h. (B) Recalibration during a nest glimpse under the natural or mirrored sky. Orange, EPG bump (Eq. 2); outer blue band, sky input. The sky mapping is pulled toward the bump (Eq. 3). Under the mirror, the old notch fades as a new one forms. At 180 s the sky is re-anchored. Right, celestial compass error over the glimpse. (C) Test under the natural sky. Left, predicted bump at test. right, model predictions of mean headings (red diamonds) and observed headings at 150 cm (dots, individuals; mean ± 95% CI).

**Figure 4.**
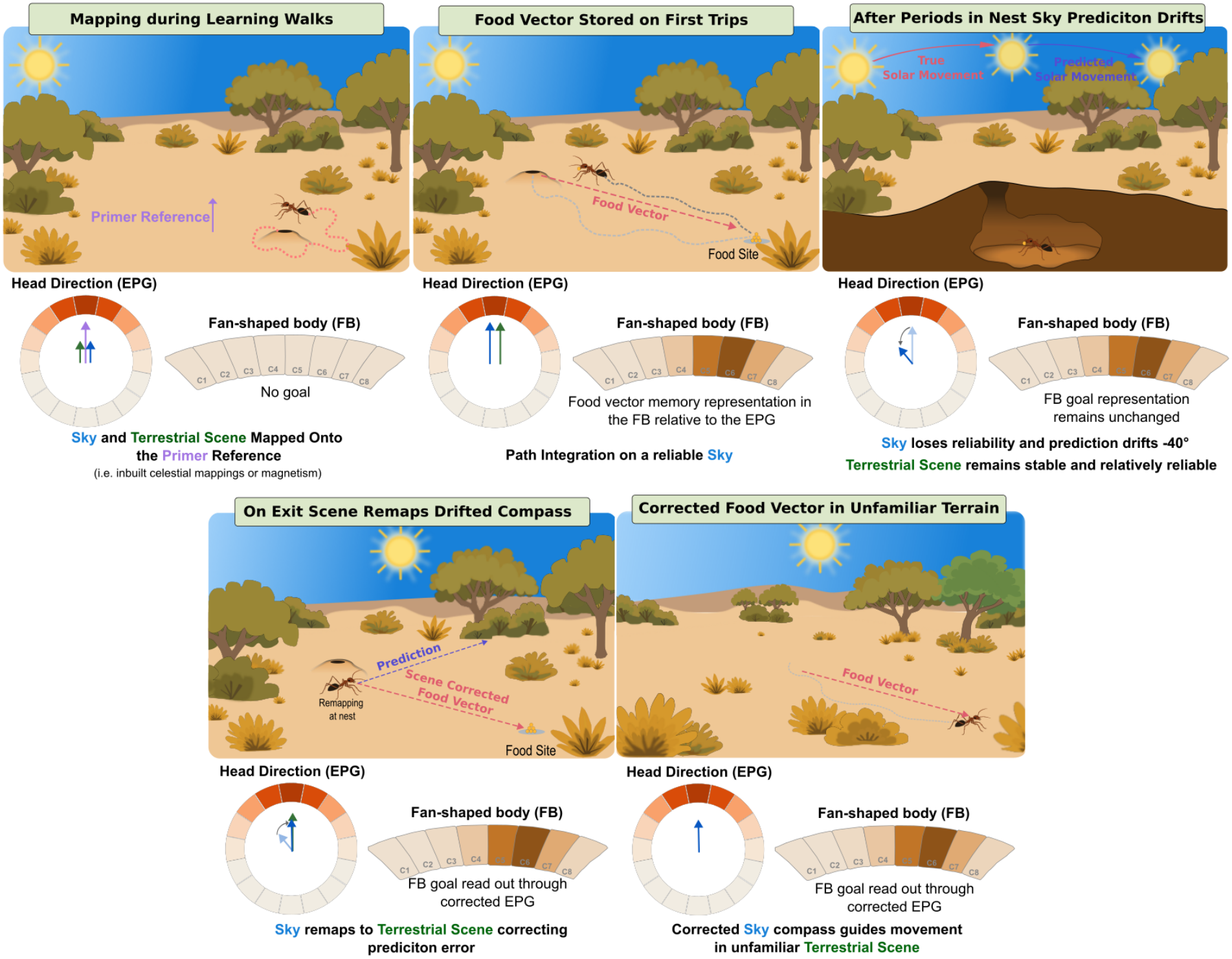
A reliability-based compass predicts how central-place foragers keep stored vectors accurate across time in the nest. Unlike migrants, which can sample the sky continuously, central-place foragers spend hours in the nest without a view of the sky and must predict its movement. Scenario based on the model’s principles (Figure 3; STAR Methods). Top, forager’s behavioural signature. Bottom, the head direction compass (EPG ring) with the sky, terrestrial scene and primer mappings, coupled with the food goal representation in the fan-shaped body (FB, columns C1-C8). During learning walks, the sky and the nest’s terrestrial scene are mapped onto the compass against a primer reference. This primer can simply be the initial state of the ring bump, whose direction is arbitrary, or a stable external reference such as an inbuilt celestial mapping^13^ or the geomagnetic field^28^. Here the FB holds no goal yet. Once the individual begins its first foraging trips the path integrator, operating on a current reliable celestial compass, stores a food vector in the FB. This storage is a direction relative to the Head direction EPG. During periods in the nest when the sky cannot be observed, its reliability decays and its clock driven prediction drifts, shifting the compass. In contrast the terrestrial scene stays relatively stable and reliable. Upon exiting the nest, the true sky and the individual’s prediction representation in the EPG will conflict, meaning the food vector would be read out within an incorrect head direction frame. The familiar nest scene can remap this drifted compass, correcting the prediction. The food vector can then be read out through the correct compass, guiding the navigator back to the food site after solar movement, even through unfamiliar terrain. Arrow length and opacity show reliability.

For each condition, we ran the model once for each individual ant tested, with its corresponding time in darkness and glimpse duration. For the Unfamiliar Glimpse, the unfamiliar scenes were assumed to have no mapping, M_T_ = 0, resulting in no reliability, R_T_ = 0. The model therefore predicts no remapping of the celestial compass during an unfamiliar glimpse. Unfamiliar Glimpse condition headings thus represent the erroneous solar prediction after darkness (consistent with^13^). The model correctly predicted the headings for all Nest Glimpse conditions (Figure 4C). After 1.5–5 h in darkness, the reliability of celestial cues has considerably fallen (R=∼0.3), while the familiar scene remains reliable (R=0.9). Under the natural sky, a 60 s or 180 s nest glimpse corrected this PI error (model: −14° and −2°; observed in *C. velox*: −14.5° and 20.9°). Coupled with a mirrored sky, a glimpse of the familiar nest scene rotated the sky mapping 180° (model: −179°; observed: 153.1°). Contrast this with foragers collected and tested immediately, with a current and thus reliable mapping of celestial cues (R_S_ = 1). Here, the mirrored sky during glimpse resulted in no remapping (model: 0°; observed: −14.7°). All model remappings predictions fell within the 95% CI of observed headings.

An emergent property of the model is that the same ruleset produces view learning: with a reliable sky and a novel scene (R_S_ = 1, R_T_= 0), the scene’s mapping builds up from zero in the direction the sky indicates. The scene is therefore learned relative to whatever the celestial compass currently indicates, errors included. During an unfamiliar glimpse, the model begins mapping the new scene onto the ∼40° rotated solar prediction, so the ant would learn that scene with the same error (Figure S2).

After a period in darkness, the celestial input is the ant’s clock-driven solar prediction^13^ and the nest glimpse corrects how this is mapped onto the compass. Remapping therefore changes the ant’s sense of its own heading, encoded by the EPG bump, not its stored goals. Vector memories in the fan-shaped body would remain unchanged but would be read out through an updated EPG compass, explaining why mirrored foragers did not become disoriented but ran a coherent yet reversed home vector, heading away from the nest under the natural sky (Figure 2B).

### Cue reliability, not cue type, sets the internal compass

Path integration and the celestial compass are known to organize how insects learn terrestrial views^29,30^. Here we show that these familiar views can remap a drifted celestial compass, anchoring the currently visible sky to the head direction system as indicated by the panorama. This finding gives two insights into the insect brain. First, the celestial compass, while central to insect navigation, is not fixed, and its mapping remains plastic well after learning walks, losing weight within hours when out of sight. This rapid reliability decay is well suited for use of a cue whose position is in constant motion^15,18^. Additionally, ants are well known to store views in the mushroom bodies^31^. The present results show that these views are also mapped onto the CX compass, likely through similar pathways to the visual ring-neuron inputs described in *Drosophila*^15,18^. Given the nest scene can still anchor the compass after hours in darkness, terrestrial mapping must last much longer than the sky’s, implying the presence of long term plasticity at the ring neuron-EPG synapses.

The relative reliability of celestial and terrestrial cues then determines how strongly one cue provides the scaffolding reference for the other. This fits the ecological needs of navigating ants. During early exploration, when the surroundings are unfamiliar, the celestial compass guides the mapping of terrestrial cues. After a long stay in the nest, the sky becomes unreliable, but now the heading system of the ants is strongly anchored to the familiar panorama, which therefore can recalibrate the celestial mapping upon departure (Figure 4). As remapping hinges on the sky’s mapping having first decayed, a recently anchored sky is protected from remapping. Only after its reliability has fallen can a familiar scene correct it, so that long-term stored vectors, when read out through a nest corrected compass, still point to the food despite the sun having moved.

This anchoring of reference frames may begin before the sky is learned at all. During their first learning walks, ants’ gaze directions appear to align with the geomagnetic field^32^, potentially providing the initial primer reference against which the sky and nest’s terrestrial scene are mapped^33^. Because recalibration depends on uncertainty in the celestial estimate rather than on darkness, the same process may explain how unfamiliar skylines anchor lunar tracking^8,16^. Nocturnal bull ants cannot track the moon’s movement when the skyline offers no directional information, but can when an unfamiliar yet informative skyline is visible. Such a skyline may first be learned against the reliable, recently anchored lunar compass, then operate reciprocally as the anchor for lunar movement, aligning with the same reliability-dependent process^8,34^.

More broadly, these results address a fundamental challenge for central-place foragers. Unlike migrants, which can sample the sky continuously during travel^35,36^, central-place foragers leave the outside world for periods in the nest, during which celestial movement cannot be observed. Falling back on celestial predictions is broadly useful, yet these internal predictions are imperfect^13^. Familiar scenes, especially around the nest, provide a stable mapping reference at exactly the moment the forager emerges. Each nest departure therefore offers an opportunity to re-anchor the celestial compass before heading out into unfamiliar terrain (Figure 4). This may explain why experienced foragers perform ‘re-learning’ walks around the nest on the first trip of the day, even though the nest scene is unchanged. This re-learning may be a misnomer as these walks may instead be remapping walks, re-anchoring the overnight sky prediction to the familiar panorama.

## Methods

### Study Site and Species

Pilot glimpse experiments were conducted on one *Cataglyphis nodus* colony in Strofylia National Park, Kalogria, Greece (38°09′01.53″N, 21°22′22.69″E), in June 2026. Main Experimental testing for the glimpse and sky-compass mirroring experiments were conducted on two *Cataglyphis velox* colonies in the Tablada pastureland, Seville, Spain (37°21′53″N, 6°00′28″W), in September 2026. Both species forage solitarily relying on panoramic visual cues and path integration (PI) for navigation. PI combines compass-derived heading information with distance travelled estimates to maintain a continuously updated home vector, while panoramic landmarks provide an additional source of navigational guidance^4,29^. *Cataglyphis nodus* inhabits visually complex open forest environments of the Eastern Mediterranean. Experienced foragers rely strongly on visual cues, while learning walks contribute to nest-panorama acquisition and initial celestial-compass calibration^22,32,37^. *Cataglyphis velox* inhabits semi-arid environments characterised by grass tussocks, scattered bushes, and distant trees and structures. Foragers use panoramic visual information and form stable, idiosyncratic routes between nests and food sites^30,38–40^.

### Solar Azimuthal Predictions and Solar Recalibration

To maintain a celestial compass when the sun’s current position is unavailable, animals must predict its course, or solar ephemeris. This prediction can be approximated by a step between hemispheres, in which the predicted solar azimuth remains relatively stable during the morning and afternoon but shifts rapidly around solar noon, from the eastern to the western sky^10,11^. Recent work has demonstrated that ants can combine linear extrapolation with a hemispheric step when predicting the lunar course^8^, while solar evidence from *C. nodus* and *C. velox* further suggests that solar-azimuth prediction incorporates both an east/west hemispheric step-like transition and clock-based interpolation, resembling linear extrapolation^13^. An inherent property of this prediction system is the systematic directional errors when ants are deprived of celestial cues for several hours^13^. Before the predicted step between hemispheres, ants estimating the relatively slow morning sun will underestimate the sun’s actual movement as it speeds up approaching solar noon, producing a clockwise distortion of the path-integrator from the true direction. After the hemispheric step, the predicted solar position shifts to the western sky, which results in ants overestimating the sun’s actual azimuthal movement and producing a counterclockwise distortion (Figure 1; note these rotational directions are for the northern hemisphere). This error shrinks only later in the day, as the prediction and sun’s actual position converge^8,13^.

At our *C. velox* site, the ants’ predicted step occurred at ∼13:00 local time (CEST), ∼80 min before true solar noon (14:20 CEST^13^). Because the path integrator holds a fixed angle between its goal heading and the predicted sun position, after the step the path-integrator heading was rotated ∼40° counterclockwise from the true nest compass direction. All *C. velox* tests were conducted after ∼13:00, so every forager carried this predictable PI distortion, against which we tested whether familiar landscapes can recalibrate the path-integrator heading.

For the *C. nodus* pilot experiment, our testing window was limited, so glimpse experiments were conducted near solar noon, when individuals could be tested on either side of their predicted step. Before the step, ants were expected to exhibit large clockwise distortions of their path-integrator heading from the true nest direction, as observed during June testing.

### Glimpse Experiments: Cataglyphis velox

#### Collection and hold procedure

Arenas were established around two *Cataglyphis velox* nests (Nest 1 and Nest 2 separated by 1.2 km) and extended around feeder sites 10m from the entrance. 5cm wide plastic barriers were anchored in the ground to restrict foraging to the arena while allowing ants to view the surrounding panorama. These arenas formed a semi-circular barrier ∼50cm around the nest, extending into a 120cm wide 10.5m channel out to the feeder where another semi-circular curve enclosed the nest and feeder into a single arena. Each feeder was stocked with cookie pieces (Dansk™). Individual foragers collecting food between 11:00 and 11:30 were captured immediately after picking up food and placed in an open-top plastic container, allowing them to observe the sky while the remaining foragers were collected. At 11:30, each individual was transferred to a separate plastic phial and held in a darkened box without access to visual cues. At 11:30 (Seville, Spain, September 2026), the sun’s azimuthal position was 121° (ESE), with an elevation of 39°, and an azimuthal speed of 14°/h. In all darkness conditions, foragers were held in darkness from 11:30 until after the predicted hemispheric step (∼13:00^13^). Each then received a single glimpse, either at the nest or at an unfamiliar site, and was tested immediately afterwards. Foragers were held in darkness for 1.5–5 h before their glimpse. Current-vector foragers (see below) were tested directly after capture, without a hold.

#### Glimpse procedure - C. velox

At Nest 1 prior to testing, each individual was randomly assigned to one of two glimpse conditions. Just as in preliminary testing half of individuals were assigned to a Nest Glimpse condition while the other were assigned to an Unfamiliar Glimpse condition (Unfamiliar site – 95m from the nest). Glimpse and test procedures followed a lengthened glimpse period (60 s) from our preliminary testing in *Cataglyphis nodus* (30 s), where we observed significant yet incomplete heading changes (Figure S1). In the Nest Glimpse condition, each ant was released at the nest entrance, where it could observe the sun’s position with the familiar nest panorama, while the arena walls prevented individuals from immediately following their vector past the nest. In the Unfamiliar Glimpse condition, each ant was released at an unfamiliar site (within a 120 cm arena) 95 m from the nest, where it could observe the sun’s position with an unfamiliar terrestrial panorama. Thus, both conditions provided access to the current sun’s position, but differed in the associated terrestrial scene visible during the glimpse. Individuals were transported in darkness to their assigned release sites and released for 60 s before being recaptured. During Nest Glimpse releases, the nest entrance was blocked with a flat plastic disk to prevent ants from entering the nest. After the glimpse, individuals were recaptured and transported in darkness to the testing site.

At Nest 2, individuals were again randomly assigned to the Nest Glimpse and Unfamiliar Glimpse (90m from nest). For this glimpse procedure, individuals were transferred in darkness and placed into a cylindrical glass jar (10 cm diameter, 10 cm high) which was placed inverted, lid down at the nest. The transparent walls and base allowed the ant to view both the full surrounding panorama and the sky, including the sun, while preventing it from leaving the release site or entering the nest. This jar was placed either at the Nest entrance or the unfamiliar site, under an opaque plastic box and was then uncovered for 180 s, allowing the individual to observe the sun’s position paired with the familiar or unfamiliar panorama. The jar was re-covered and the individual was immediately transferred to the testing site (150m) and released.

#### Testing procedure - Cataglyphis velox

At both Nest 1 and Nest 2 after the glimpse, individuals were recaptured and transported in darkness to their respective unfamiliar testing site, 85m and 150m from the nest, respectively. Vegetation was cleared from the testing area and a 3m × 3m grid was constructed using pegs and string. A high-definition Lumix camera was positioned 1.5 m above the ground and oriented downward. Each forager was released at the centre of this grid and filmed as it chose a heading direction (4K resolution, 25 fps). In addition to video data, we also collected path data via a pen and grid paper until the individual left the testing grid. After testing, individuals were recaptured, marked as tested (Tamiya) and returned to the nest.

### Mirrored Glimpse Experiments: *Cataglyphis velox*

#### Procedure - *Cataglyphis velo*x Nest 1

Mirrored-sky glimpses were conducted at Nest 1 following the general protocol above. Because testing (14:00–16:30) occurred well after the predicted step, foragers relying on their path integrator were expected to head counterclockwise of the true nest direction. Here, the glimpse was coupled with the sun’s position mirrored by 180°. Just before the glimpse, individuals were transferred to the glass jar and placed at the nest entrance or the Unfamiliar site (covered with an opaque plastic box). When the cover was removed, two experimenters held 40 × 120 cm mirrors that, from the ant’s perspective, obscured the Sun’s true position and created a reflection of the Sun in the opposite direction (180° from its true azimuth). The mirror obscuring the Sun also reflected a portion of the sky 180° from the Sun’s position, where the degree of skylight polarisation is typically greatest^41^. These mirrors were held stationary, mirroring the sun and sky pattern during the entire 180 s glimpse, then the jar was recovered and transported to the distant site where the individual was immediately tested using the 3m × 3m grid. Importantly, testing occurred under a natural, unmirrored sky (Sky mirroring only occurred during the glimpse to assess the nest panorama’s ability to recalibrate the celestial compass).

As all previous testing was conducted with a period of darkness, we conducted a final control set of conditions using the mirrored sun Glimpse procedure to test if the recalibration of the celestial compass could occur with a current vector. Here Nest 1 individuals were collected at the feeder and immediately transferred to the covered jar. These Current Vector individuals were assigned to the Nest or Unfamiliar Glimpse condition and then immediately glimpsed at the Nest or the Unfamiliar site for 180 s with the sun and sky mirrored, identical to the previous darkness procedure. After the glimpse they were transferred (< 2min) to the testing site and released at the centre of the 3m × 3m grid (foragers were tested between 12:00 to 17:30).

### Path Digitisation

Videos were digitised using custom Python code to generate minimum-intensity composite images at 25 fps, enhancing the visibility of the ant’s trajectory against the stationary background. Paths were manually digitised, blind to condition, by tracing the trajectory across the composite image stack until the ant left the camera’s field of view, which reliably captured trajectories up to approximately 60 cm from the release point. The path’s coordinates were converted to centimetres using a perspective calibration based on the release point and four corners of the calibrated grid. Initial heading was calculated as the bearing from the release point to the ant’s position 50 cm away. *Cataglyphis velox*’s trajectories were also recorded on graph paper as ants traversed the 3 m × 3 m grid, allowing paths to be analysed up to ∼1.5 m from the release point as the ant left the grid area.

### Statistical Analysis

All headings were measured from each forager’s release point. From the videos we extracted each foragers initial heading at 50cm radius from release, while the overall heading, our primary measure, was determined as the direction at which a forager first crossed a 150cm from release. As this distance lay outside our overhead camera’s field of view, these overall path headings were taken from the graph-paper paths. For the parts of the paths included in both the digitized video and graph-paper paths we checked that these headings agreed, finding a high correlation between video and paper recorded headings (circular correlation, r = 0.90, p < 0.001). All headings are expressed relative to the true nest direction (0°). As some foragers performed a loop near the release point before selecting a direction, leading them to skirt the 50cm and 150cm distances, we also characterised each forager’s full path using second-order analysis^42^. Each path was sampled at 1 cm intervals beginning at 20 cm from the release point to its grid exit. Each path was then summarised as a single mean vector. Group-level orientation of these vectors was tested with Moore’s modified Rayleigh test^42^.

For each group, we calculated the mean vector (μ) and its 95% confidence interval^42^. Rayleigh tests were used to determine whether foragers in each group shared a common heading direction; groups with a significant Rayleigh test (p < 0.05) were considered oriented at the group level^42^. For oriented groups, we assessed alignment with the true nest direction by testing whether 0° fell within the 95% confidence interval of the mean direction^43^.

Between-group comparisons of heading direction (Nest Glimpse vs Unfamiliar Glimpse within each condition) were first assessed against the assumptions of the Watson–Williams test (von Mises distribution and equal concentrations^42,43^). When these assumptions were not met, groups were compared using Mardia–Watson–Wheeler tests and Watson’s non-parametric test for a common mean direction^44^. When Watson–Williams assumptions were met, we also report mean differences via Watson–Williams F-tests. Full-path mean vectors were compared between groups with Batschelet’s non-parametric two-sample test^42,43^.

### Model: reliability-weighted recalibration of the celestial compass

Each cue’s mapping onto the heading direction compass is represented as a vector.

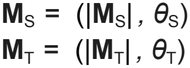

Here, *θ*_S_ and *θ*_T_ indicate the compass direction of the sky (S) and the terrestrial scene (T) compass (nest at 0°, clockwise positive).

|**M**_S_| and |**M**_T_| are the vector length representing how well each cue is learned. For experienced foragers, both the sky (|**M**_S_|) and the nest’s panorama (|**M**_T_|) were given fully learned mappings of 1 as both are known to be calibrated during learning walks^22,33^, while an unfamiliar scene would have a |**M**_T_| of 0, having never been mapped.

**u**(θ) = (cos θ, sin θ) is a unit vector pointing in the direction θ. Multiplying this by R gives a vector pointing in the cue’s heading, with a length equal to its reliability.

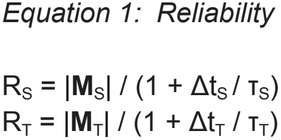

Δt_S_, Δt_T_ represents the time since each cue was last anchored.

τ_S_, τ_T_: how quickly each cue’s internal estimate is discounted. This is short for the sky (τ_S_ = 1 h) and long for the terrestrial scene (τ_T_ = 24 h). Evidence of terrestrial scenes being discounted through time 3h-24h^24^.

A cue’s reliability is a combination of two independent factors, how well that cue’s mapping has been learned and how long it has been since the cue was last anchored.

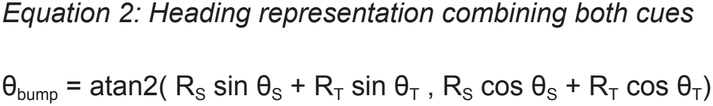

θ_bump_ is the heading represented by the activity bump in the compass ring^17,18^.

θ_S_, θ_T_ are the headings indicated by the sky (S) and by the terrestrial scene (T), each converted to its current mapping onto the compass.

Each cue contributes a vector of length R pointing at its indicated heading. The two vectors are summed, and θ_bump_ is the direction of the result.

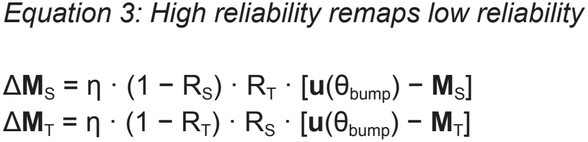

Δ**M**_S_, Δ**M**_T_ are the change in each cue’s mapping vector per time step. Each mapping is pulled toward a more reliable mapping (a unit vector) pointing at the current heading.

[**u**(θ_bump_) − **M**] is the mismatch between the cue’s current mapping and a fully learned mapping at the bump heading. Each step moves the tip of the mapping vector in a straight line toward the target. A small directional mismatch therefore mainly rotates the mapping. A large mismatch, such as the 180° conflict under the mirrored sky, first shortens it, making the cue transiently less reliable, before it regrows in the new direction. A novel terrestrial scene, (**M**_T_ = 0) builds up from zero in the direction of the sky anchored heading.

η is the remapping rate. This value was calibrated from the *C. nodus* pilot, in which 30 s nest glimpses removed 57% of the error relative to unfamiliar glimpses (bootstrap 95% CI 25–90%), giving η = 0.038 s^−1^ (95% CI 0.019–0.092) for the hold-dependent reliabilities of that experiment. Rate was fitted from the observed uncorrected error (122.0°) to the nest-glimpse condition mean heading (52.3°).

(1 − R_S_), (1 − R_T_) is the cue’s own unreliability. A reliable cue with R = 1 is protected from remapping while an unreliable cue is easily remapped.

R_T_, R_S_ is the reliability of the other cue. Remapping only happens when a reliable alternative is available to remap against. When no reliable reference is present, no remapping happens.

#### Simulations

The model was run once for each *C. velox* forager with each Δt_S_ and Δt_t_ equated as each forager’s time in darkness, from 11:30 to its glimpse (Δt_S_ = 1.6–3.8 h). Current-vector foragers had Δt_S_ and Δt_T_ = 0. The celestial mapping at the start of the glimpse (**M**_S_) was set at a length of 1, pointed at the solar prediction error of its condition, taken as the mean heading of that condition’s paired unfamiliar-glimpse foragers. Here, the model produces no recalibration when the sky prediction is paired with an unfamiliar scene that has no mapping (**M**_T_ = 0; Nest 1, −41.2°; Nest 2, −37.1°; Nest 1 mirror, −38.4°). Under the mirrored sky, the sky-indicated heading was rotated by 180° (θ_S_ + 180°). Equations 2–3 were integrated in 1s steps over the glimpse (60 s at Nest 1; 180 s at Nest 2 and in the Nest 1 mirror conditions). During the glimpse, mappings were updated continuously, while Δt for each cue was held at its pre-glimpse value. Because the glimpse re-anchors the sky, Δt_S_ was reset to 0 upon the glimpse end. A never-anchored terrestrial scene has no time-dependent decay, so its unfamiliarity and unreliability is carried entirely by its zero mapping. At the test, under the natural sky at an unfamiliar site, the model ants’ headings were set by the sky alone, so the predicted heading was the direction of the sky mapping (θ_S_) at the end of the glimpse.

### Cataglyphis nodus also show evidence of correcting celestial compass error

#### Collection and hold procedure

*Cataglyphis nodus* foragers were trained to a feeder site 10m from the nest entrance, which was stocked with cookie pieces (Dansk^™^). Individuals collecting food between 10:00 and 10:30 were captured immediately after picking up a food item and placed in an open top plastic container, allowing them to observe the sun while all individuals were collected. At 10:30, each individual was transferred to individual plastic phials and held in a shaded, darkened box without access to visual cues. At 10:30 (Kalogria, Greece, June 2026), the sun’s azimuthal position was 98° (E), with an elevation of 49°, and an azimuthal speed of 10°/h. Individuals were held in darkness until testing after the predicted solar hemispheric step. Testing was conducted between 13:38 and 14:36.

#### Testing procedure

Prior to testing, each ant was randomly assigned to one of two 30 s glimpse conditions. In the Nest Glimpse condition, each ant was released at the nest entrance, where it could observe the sun’s position with the familiar nest panorama. In the Unfamiliar Glimpse condition, each ant was released at an unfamiliar site 100 m from the nest, where it could observe the sun’s position with an unfamiliar terrestrial panorama. Both conditions therefore provided access to the current sun position but differed in the terrestrial scene visible during the glimpse. Individuals were transported in darkness to their assigned release sites, released for 30 s, and then recaptured. During Nest Glimpse releases, the nest entrance was blocked with a flat plastic disk to prevent ants from entering the nest. After the glimpse, individuals were transported in darkness to the testing site, 200 m from the nest, which was visually distinct from both the nest surroundings and the unfamiliar glimpse site. Vegetation was cleared from the testing area, and a high-definition Lumix camera was positioned 1.5 m above the ground and oriented downward. Each forager was released at the centre of a 50 cm radius goniometer and filmed as it chose a heading (4K resolution, 25 fps) until it left the camera’s field of view (56–98 cm from release). After testing, individuals were recaptured, marked as tested (Tamiya paint) and returned to the nest.

Tracks were digitised and centred on the release point, with the nest direction at 0°. To exclude the initial disturbance of the release procedure, the path within 20 cm of the release point was discarded, matching the 20 cm exclusion used for the full-path vector in the main *C. velox* analysis. Each forager’s heading was taken as the bearing from its exit from the 20 cm radius to the end of its track. Within-group orientation and between-group differences were tested as for *C. velox* (see Statistical analysis).

#### Results

*Cataglyphis nodus* showed evidence of this terrestrial scene-linked-remapping of the celestial compass but this correction was incomplete with a 30 s glimpse. Nest Glimpse foragers (n = 22) were oriented closer to the nest direction (μ ± 95% CI = 52.3° ± 39.6°; R = 0.45, Rayleigh’s test, Z = 4.45, p = 0.01) than Unfamiliar Glimpse foragers (n = 23), which were oriented further away from the nest (μ = 122.0° ± 20.3°; R = 0.73, Z = 12.19, p < 0.001; Watson’s test, Y = 10.35, p = 0.001), suggesting a partial correction. Furthermore, a subset of Nest Glimpse foragers (n = 6) corrected their vector fully, although headings were not clearly bimodal. Yet, during testing many foragers given this brief glimpse did not appear to recognise the nest area before following their PI away from the nest entrance and into areas opposite the feeder, where the views were less familiar. This limitation prompted the longer glimpse durations used for our main analysis in *C. velox* (Figure S1).

## RESOURCE AVAILABILITY

### Lead contact

Requests for further information and resources should be directed to the lead contact, Cody A. Freas or Amany Amin

### Materials availability

This study did not generate unique reagents.

### Data and code availability

All code and data will be made available upon publication at Github: https://github.com/freascody/Remapping_Model.git.

## ACKNOWLEDGMENTS

We thank Xim Cerdá for assistance with the field site access. This work was supported by the European Research Council (RESIL-ANT - 101125881). P.S. was supported by the Deutsche Forschungsgemeinschaft (DFG, German Research Foundation) - project no. 499479766.

## AUTHOR CONTRIBUTIONS

Conceptualization, C.A.F., A.A. and A.W.; Methodology, C.A.F., A.A., P.S.and A.W.; Investigation, A.A., P. S. and C.A.F.; Formal analysis, A.A. and C.A.F.; Software (model), C.A.F. and A.A.; Visualization, C.A.F. and A.A.; Writing, original draft, C.A.F. and A.A.; Writing, review & editing, all authors; Supervision, C.A.F. and A.W.; Funding acquisition, A. W.

## DECLARATION OF INTERESTS

The authors declare no competing interests.

## Notes

### Competing Interest Statement

The authors have declared no competing interest.

### Summary of Updates

Fixed author order. Fixed a few typos Updated Figure S3 (have covered images of people)

