## Supplemental Figure for "Familiar landscapes remap the celestial compass in desert ants"

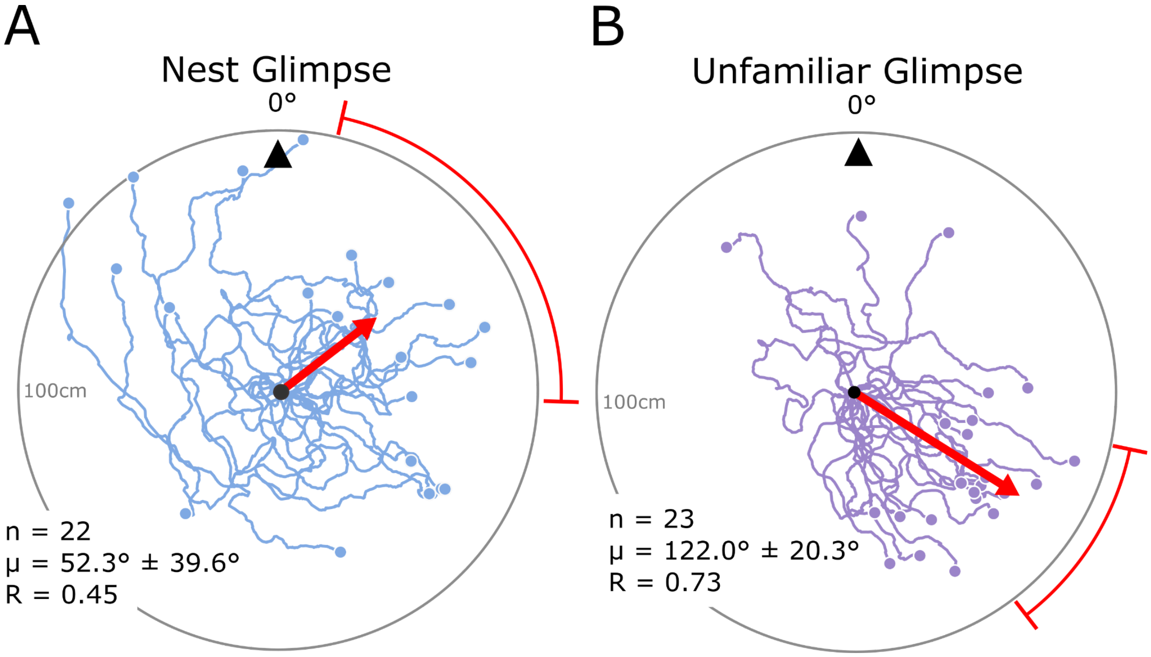


**Figure S1. *Cataglyphis nodus* foragers given a brief (30 s) glimpse of the current sun with the familiar nest scene partially correct their solar prediction error.** Foragers were collected at a feeder 10 m from the nest, held in darkness for 3–4 h and then given a 30 s glimpse at either the familiar nest scene or an unfamiliar scene 100 m from the nest. After the glimpse, foragers were recollected and immediately transferred to a distant test site (~200 m from the nest), where their paths were filmed from above until they left the camera’s FoV. To exclude the initial bolts after release, paths are shown from each forager’s first crossing of 20 cm from the release point and re-centred at that point. Foragers that glimpsed (A) the nest entrance ($n = 22$) or (B) an unfamiliar site ($n = 23$). Mean headings from the 20 cm crossing (Nest Glimpse: $\mu \pm 95\%$ CI $= 52.3° \pm 39.6°$; Unfamiliar Glimpse: $\mu \pm 95\%$ CI $= 122.0° \pm 20.3°$). Mean headings were significantly different (Watson’s common mean direction test, $Y = 10.35$, $p = 0.001$; Mardia–Watson–Wheeler test, $W = 10.05$, $p = 0.007$). Lines show individual paths and circles show the end of each path. Black arrow, true nest compass direction. Red arrows, mean direction ($\mu$) and length ($R$). Red arcs, 95% CI.

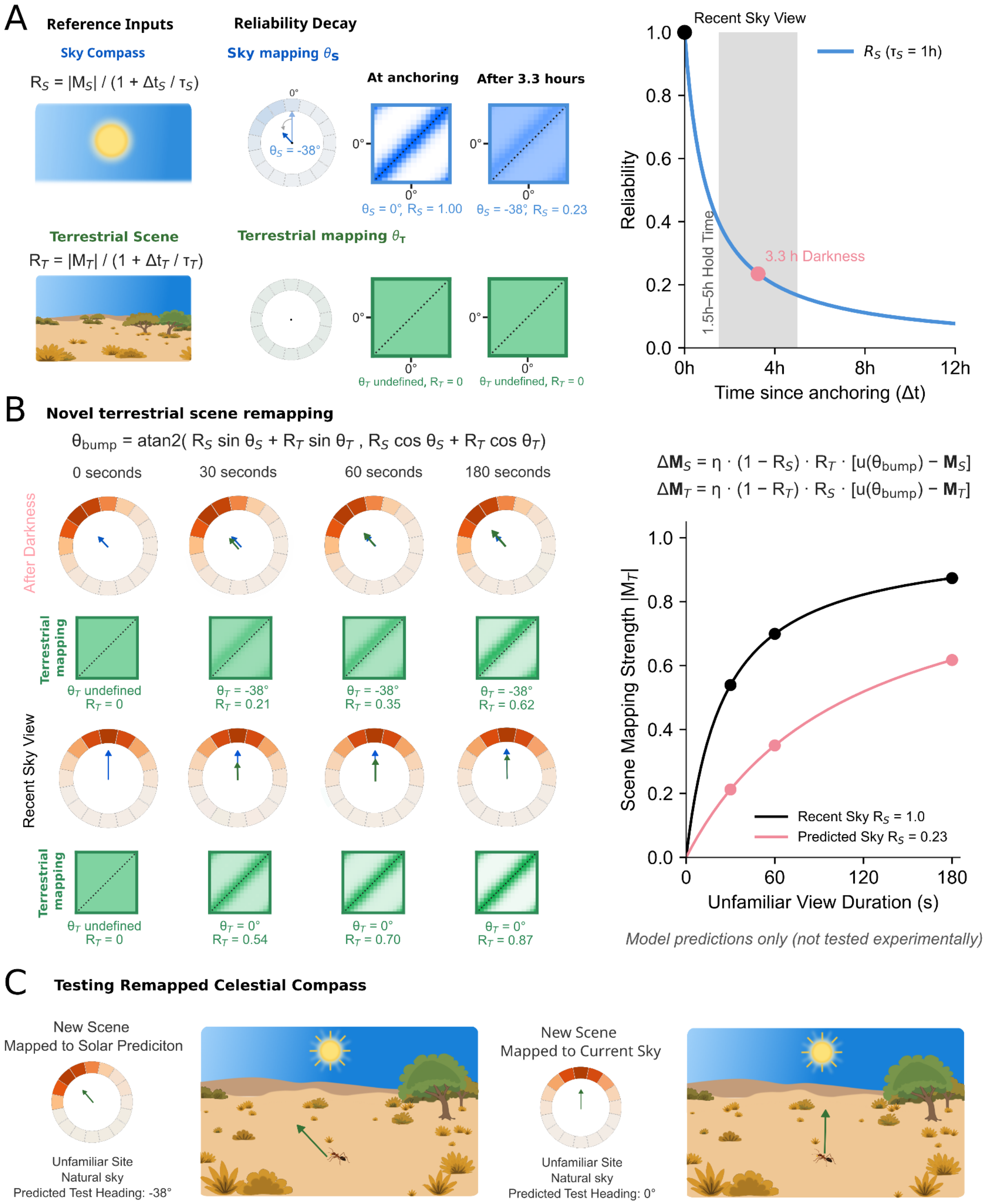


**Figure S2. Reliability-gated plasticity in the head-direction circuit maps novel views onto the compass via celestial cues.** Model predictions only. Insects learn terrestrial views relative to their celestial compass[1,2] and the same reliability rule reproduces this process. (A) Each cue maps onto the compass as a vector (direction, heading indicated; length, reliability). A novel scene has no mapping ($R_T = 0$) while a recently seen sky is fully mapped and reliable, whereas after 3.3 h in darkness the sky mapping has drifted ($\theta_S = -38°$) and becomes unreliable ($R_S = 0.23$). Ring shading and arrow length show reliability. The matrices show ring neurons to EPG weights, with a notch of depressed weights marking the mapping. (B) Shows terrestrial scene mapping when a novel scene is first observed. The scene mapping grows in the direction of the EPG bump, which is anchored by the sky. Learning occurs rapidly with a recently anchored sky and more slowly with a predicted sky, as scenes are learned in proportion to the sky’s reliability. (C) Test prediction under the natural sky. The terrestrial scene is mapped onto the sky-informed compass reference. If this is a predicted sky after darkness, the prediction (−38°) is encoded into the learned views. A recently anchored sky maps terrestrial scenes correctly.

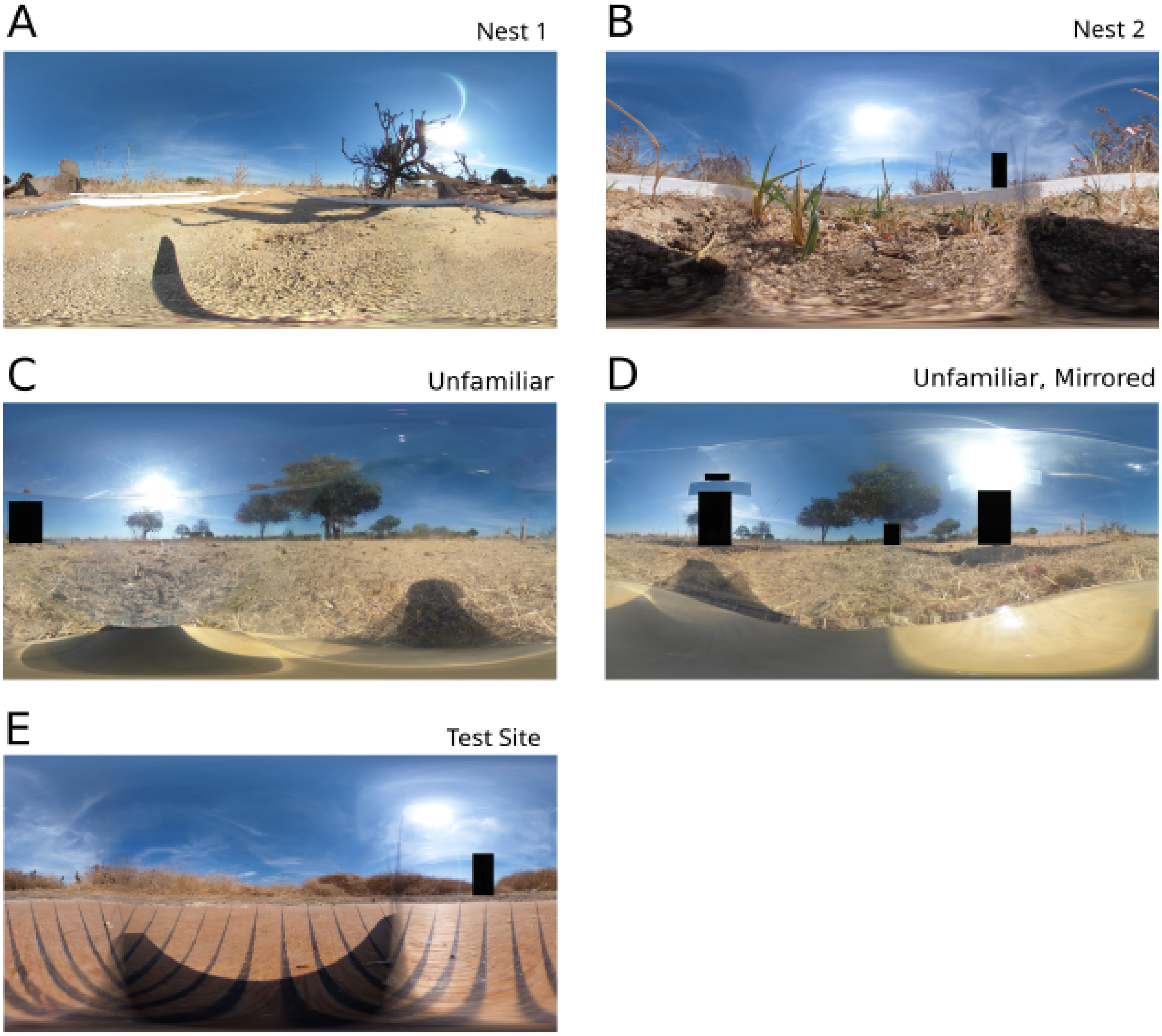


**Figure S3. Panoramic views of the experimental sites in Seville, Spain, captured using a 360° camera (RICOH THETA, Ricoh Company, Ltd., Tokyo, Japan) at ground level.** (A) Nest 1, (B) Nest 2, (C) unfamiliar site, within the jar (D) unfamiliar site under the mirrored condition, also within the jar and (E) test site. Black boxes hide C.A.F, A.A.A and A.W. as per repository guidelines.

### Table S1. Within condition heading statistics

| Experiment | Glimpse Condition | n | Measure | $\mu$ ± 95% CI | R | Test statistic | p |
| --- | --- | --- | --- | --- | --- | --- | --- |
| **Nest 1, Darkness (60 s)** | Nest | 15 | 50cm | −27.9° ± 25.9° | 0.73 | $Z = 7.90$ | $< 0.001$ |
| Nest at 0° | | | 150cm | −14.5° ± 27.3° | 0.7 | $Z = 7.35$ | $< 0.001$ |
| | | | Full Path | −27.5° | — | $R^* = 1.63$ | $< 0.001$ |
| | Unfamiliar | 16 | 50cm | −78.3° ± 20.0° | 0.84 | $Z = 11.28$ | $< 0.001$ |
| | | | 150cm | −41.2° ± 19.3° | 0.86 | $Z = 11.79$ | $< 0.001$ |
| | | | Full Path | −60.3° | — | $R^* = 1.92$ | $< 0.001$ |

| | | | | | | | |
|---|---|---|---|---|---|---|---|
| **Nest 2, Darkness (180 s)** | Nest | 11 | 50 cm | 39.5° ± 22.3° | 0.89 | Z = 8.79 | < 0.001 |
| Held in glass jar | | | 150 cm | 20.9° ± 24.5° | 0.84 | Z = 7.84 | < 0.001 |
| Nest at 0° | | | Full path | — | — | R* = 1.56 | < 0.001 |
| | Unfamiliar | 12 | 50 cm | −25.0° ± 48.4° | 0.52 | Z = 3.23 | 0.036 |
| | | | 150 cm | −37.1° ± 23.4° | 0.84 | Z = 8.52 | < 0.001 |
| | | | Full path | — | — | R* = 1.44 | 0.001 |
| **Mirrored Sky Glimpse (180 s)** | Nest | 15 | 50 cm | 143.6° ± 24.6° | 0.75 | Z = 8.51 | < 0.001 |
| Nest 1, Darkness | | | 150 cm | 153.1° ± 42.6° | 0.51 | Z = 3.90 | 0.018 |
| Held in glass jar | | | Full path | 151.7° | — | R* = 1.54 | < 0.001 |
| Nest at 0° | Unfamiliar | 15 | 50 cm | −47.5° ± 19.5° | 0.87 | Z = 11.43 | < 0.001 |
| | | | 150 cm | −38.4° ± 20.2° | 0.85 | Z = 10.91 | < 0.001 |
| | | | Full path | −45.3° | — | R* = 1.81 | < 0.001 |
| **Mirrored Sky Glimpse (180 s)** | Nest | 13 | 50 cm | −21.2° | 0.43 | Z = 2.44 | 0.085 |
| Nest 1, Current Vector | | | 150 cm | −14.7° ± 16.1° | 0.9 | Z = 10.62 | < 0.001 |
| Held in glass jar | | | Full path | −20.0° | — | R* = 1.65 | < 0.001 |
| Nest at 0° | Unfamiliar | 12 | 50 cm | −30.2° | 0.3 | Z = 1.09 | 0.345 |
| | | | 150 cm | −7.6° ± 25.3° | 0.8 | Z = 7.73 | < 0.001 |
| | | | Full path | −16.3° | — | R* = 1.51 | < 0.001 |
| ***C. nodus* pilot, Darkness (30 s)** | Nest | 22 | Heading after 20cm | 52.3° ± 39.6° | 0.45 | Z = 4.45 | 0.01 |
| Nest at 0° | Unfamiliar | 23 | Heading after 20cm | 122.0° ± 20.3° | 0.73 | Z = 12.19 | < 0.001 |

### Table S2. Nest versus Unfamiliar Glimpse condition statistics

| Experiment | Measure | Mardia–Watson–Wheeler | | Watson's common mean | | Watson–Williams | | | Batschelet (full path) | |
|---|---|---|---|---|---|---|---|---|---|---|
| | | W | p | Y | p | df | F | p | $U^2$ | p |
| **Nest 1 Darkness** | 50 cm | 14.12 | < 0.001 | 12.1 | < 0.001 | 1,29 | 11.31 | 0.002 | 0.362 | 0.002 |
| | 150 cm | 12.31 | 0.002 | 5.68 | 0.017 | | — | — | | |
| **Nest 2 Darkness** | 50 cm | 8.83 | 0.012 | 6.15 | 0.013 | 1,21 | 8.44 | 0.008 | 0.191 | 0.046 |
| | 150 cm | 12.56 | 0.002 | 18.83 | < 0.001 | 1,21 | 15.68 | < 0.001 | | |

| | | | | | | | | | | |
|---|---|---|---|---|---|---|---|---|---|---|
| **Mirrored sky Darkness** | 50 cm | 23.35 | < 0.001 | 140.6 | < 0.001 | 1,28 | 120.23 | < 0.001 | 0.573 | < 0.001 |
| | 150 cm | 18.57 | < 0.001 | 68.31 | < 0.001 | | — | — | | |
| **Mirror sky Current vector** | 50 cm | 1 | 0.605 | 0.06 | 0.802 | | — | — | 0.038 | 0.84 |
| | 150 cm | 0.78 | 0.678 | 0.31 | 0.578 | 1,23 | 0.28 | 0.599 | | |
| ***C. nodus* pilot** | from 20cm | 10.05 | 0.007 | 10.83 | 0.001 | | — | — | | |

Headings fit to a von Mises distribution was assessed with Watson's $U^2$ goodness-of-fit test. When one or both groups departed from von Mises ($p < 0.05$) and did not meet the requirements for Watson-Williams testing, these were compared with Watson's common-mean and Mardia–Watson–Wheeler tests.
